# ML-guided Directed Evolution for Multi-objective Biosensor Design

**DOI:** 10.64898/2026.11.26.768717

**Authors:** Anirudh Palutla, John N. Koberstein, Caroline Malin-Mayor, Daniel Reep, Jihong Zheng, Brendan Chesterman-Power, Getahun Tsegaye, Jeremy Hasseman, Glenn C. Turner, Srinivas C. Turaga, Alison G. Tebo

## Abstract

Engineering fluorescent protein biosensors to optimally report on physiological dynamics requires balancing multiple competing objectives such as sensitivity and kinetics. Machine learning methods, in combination with multi-objective optimization, offer a way to accelerate this process while navigating tradeoffs, but have not yet been applied to fluorescent biosensor engineering. In this work, we screened a library of randomly-mutated GCaMP variants in cultured neurons and used the resulting dataset to benchmark sequence-to-function models. The best model architecture was then used to guide iterative *in silico* directed evolution selecting for sequences that expand the sensitivity-kinetics tradeoff curve. A set of 38 designed sequences was experimentally validated, demonstrating measured sensitivity and kinetics that strongly correlate with model predictions. The designed variants are 4.5× more likely to extend the measured tradeoff curve than a baseline of randomly-mutated variants derived from fitness-matched parents. We highlight three designed variants that are competitive with jGCaMP8s at every stimulus level - one with a larger amplitude response, one with faster decay kinetics, and one with intermediate sensitivity and kinetics. These results demonstrate that multi-objective optimization methods paired with sequence-to-function models can be used to efficiently produce competitive biosensors with diverse functional properties.

## Introduction

Genetically-encoded fluorescent biosensors are engineered proteins used to monitor physiological signals in live cells. These are typically made by combining ligand-binding domains with fluorescent proteins such that binding-induced conformational changes are coupled to fluorescence emission. A notable example is the GCaMP family of calcium biosensors^1–5^ which are constructed by flanking circularly permuted GFP with calmodulin and a calmodulin-binding peptide, which interact in a calcium-dependent fashion (Fig. 1A). Calcium biosensors have enabled population imaging of neural activity across brain regions and are thus widely used in neuroscience research^6^. GCaMP function has been improved across multiple successive generations spanning over two decades, each progressively expanding the range of neural activity that can be observed^1–4^.

**Figure 1:**
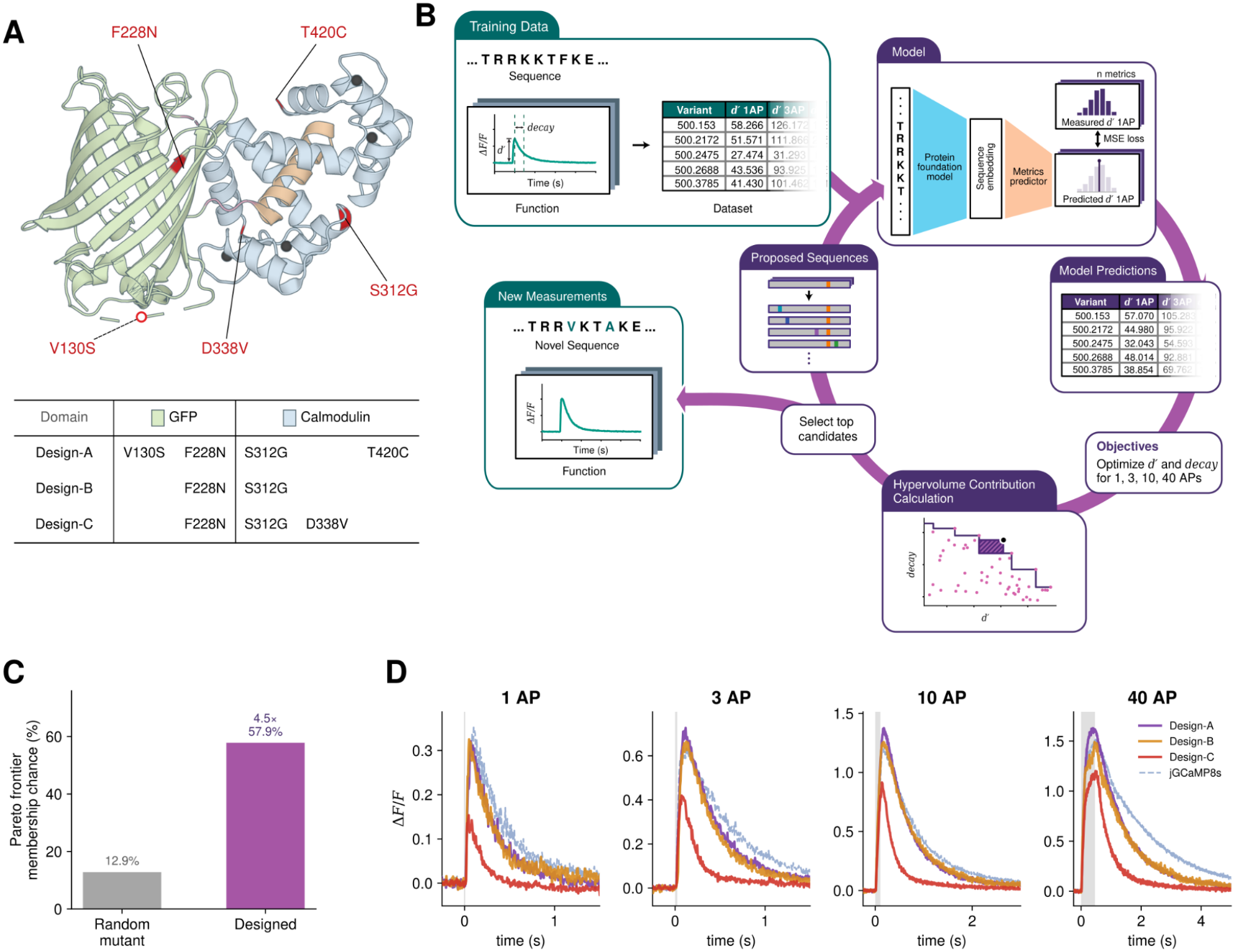
**(A)** Structure of jGCaMP8 (PDB 7ST4^4^) is shown: circularly permuted GFP is fused with calmodulin and ENOSP peptide. The mutations in three highlighted designed variants are shown in red and enumerated in the table. The GFP is colored in pale green, calmodulin in pale blue, peptide in peach, and linkers in pink. **(B)** Overview of the design loop: a sequence-to-function model is trained on a dataset of protein sequences paired with sensitivity and kinetics metrics. Candidates are ranked by their exclusive hypervolume contribution to the volume covered by the Pareto frontier of *d*′ and *decay* at 1,3, 10, 40 APs. The top-5 become parents and candidates are generated by single-site substitutions. Candidates are then passed on to the model for metric prediction. Top candidates from every round are selected for experimental validation. **(C)** Proposed variants have a substantially higher chance of belonging to the Pareto frontier (11/19) than random mutants derived from equally high-performing library variants (1,201/9,288 parent–child pairs), both within d ≤ 2 of their parent, an enrichment of 4.5×. **(D)** Fluorescence traces from the highlighted designed sequences which improve upon jGCaMP8s in either sensitivity and kinetics.

The function of a biosensor can be characterized by its fluorescence sensitivity and kinetics. For calcium biosensors, larger amplitude responses enable detection of smaller calcium transients, and faster kinetics are required to track neuronal activity at shorter timescales^4^. The most widely used sensors^2–4^ have been identified through technically difficult measurements using primary neuronal cultures^4,7^, as these provide information both about the response amplitude and kinetics in a biologically relevant setting. Often, improvements in response come at the cost of kinetics. This tradeoff – for which the underlying mechanism is not fully understood – is well-documented across GCaMP generations, each of which has produced both sensitivity-optimized and kinetics-optimized variants. Moreover, function is also activity-dependent – sequences with the largest response to a single action potential are not necessarily the most responsive to a sustained stimulus. The best variants in the library are the ones that lead on some metric or a combination of these metrics. Together, these variants form a “Pareto frontier”, and are said to be “non-dominated” or belong to a “Pareto-optimal” set (Methods). Optimization of a given protein, then, would mean advancing this frontier further outwards.

Directed evolution is a conventional method for optimizing proteins whereby improved variants are identified through an iterative process of mutagenesis to diversify sequences and screening to identify the most functional variants. The sequence search space is typically explored stochastically and often multiple rounds of screening are required to identify significantly improved variants^8^. In recent years, machine learning has emerged as a powerful tool for protein engineering^9,10^. Machine learning models trained on experimental measurements have successfully been used to guide directed evolution campaigns^11^ by narrowing the search space to a smaller number of promising candidates rather than sampling the mutational space at random, as in traditional directed evolution. This approach has been successfully implemented to efficiently optimize properties such as enzyme activity^10,12^, binding affinity^13,14^, and stability^15,16^. These examples consist of native or near-native functions of the target proteins. Biosensor function, on the other hand, is not a native property of any of the component domains — it emerges from an engineered coupling between them. Sequence-to-function models typically rely on evolutionary information, but in the case of biosensors, this does not provide a strong signal as to which mutations will improve it.

Generally, both traditional- and ML-directed evolution are used to improve a single property at a time. In cases where multiple properties determine function, as is the case for biosensors, optimizing for any of them alone collapses the tradeoff into a single direction, discarding variants that are superior along other axes. Instead, multi-objective optimization methods are required to search for variants that advance the Pareto frontier itself. Multi-objective optimization methods have previously been applied to protein engineering^17–20^, but have not yet been used to optimize biosensor performance where function is a product of sensitivity and kinetics, both of which are also activity-dependent. Prior machine learning work on GCaMP^21^ has successfully generated improved sensors, with each property (response and kinetics) modeled and screened as separate objectives. While selecting each property independently can produce variants that happen to perform well on both, such an approach does not deliberately target the tradeoff between them.

In this work, we collect a dataset consisting of fluorescence recordings in cultured neurons for 1,313 unique GCaMP variants. This dataset was used to train a sequence-to-function model combining protein language model (PLM) embedding inputs and a regression head that outputs predicted response amplitude and decay kinetics (Fig. 1B). We utilize this model in an *in silico* directed evolution framework for the simultaneous optimization of GCaMP response amplitude and kinetics. An acquisition function based on hypervolume contribution, a measure of how valuable a candidate is to the Pareto frontier, was used to select the top sequences from each iteration (Fig. 1B). The top candidates were experimentally validated and found to be on the Pareto frontier 4.5 times as often as a control set consisting of equally high-performing variants from the random mutant library (Fig. 1C). We highlight three designed variants that are competitive with jGCaMP8s in response amplitude while showing faster kinetics across all stimulus levels (Fig. 1D). These results show that modeling and optimizing for the multi-objective Pareto frontier— rather than each objective in isolation—produces GCaMP variants that extend the frontier at a rate several times that of random mutagenesis.

## Results

### Dataset

Starting with jGCaMP8s^4^, a cassette mutagenesis strategy was used to generate a library of randomly mutated sequences. In contrast to error-prone PCR, this approach generates codon-level substitutions which enables broader exploration of side-chain chemistry at each position. The library is mostly double mutants (850 variants), with some single (360 variants) and higher-order variants (92 variants with 3 mutations, 11 variants with 4 mutations) (Appendix Fig. S2). Measurements were obtained for 1,313 unique sequences from the library. Each sequence variant is screened across multiple wells (replicates) in a neuronal culture-based assay^7^ for its fluorescence response to trains of 1, 3, 10 & 40 action potentials (APs). Fluorescence traces are extracted from individual cells identified through segmentation, and aggregated to give a single fluorescence trace for each well (Methods). We extract the metrics for sensitivity (*d*′) and kinetics (*decay*) from these aggregated traces. This dataset of 1,313 variants (and jGCaMP8s) is used for all further model training and analyses.

### Benchmark of Protein Foundation Models and Regression Head Architectures

Seven protein foundation model (PFM) families and five regression head architectures (Fig. 2A,B) were evaluated for their utility in engineering GCaMP biosensors. Every combination of PFM and regression head architecture was evaluated on three distinct train-test split methodologies: random splits where randomly-selected variants are held out, “novel region” splits where variants with mutations in contiguous regions of the protein sequence are held out, and “low-to-high” splits where variants of higher fitness are held out^22,23^ (Fig. 2C; Methods). The novel region and low-to-high splits represent different extrapolation regimes, where the novel region tests for a model’s ability to extrapolate in sequence space and the low-to-high in fitness space. Some PFM families also optionally take structure or multiple sequence alignment (MSA) inputs which serve as additional conditioning prompts. Wherever applicable, all combinations of these conditioning prompts were tested. This benchmark extends an evaluation we previously reported^24^.

**Figure 2:**
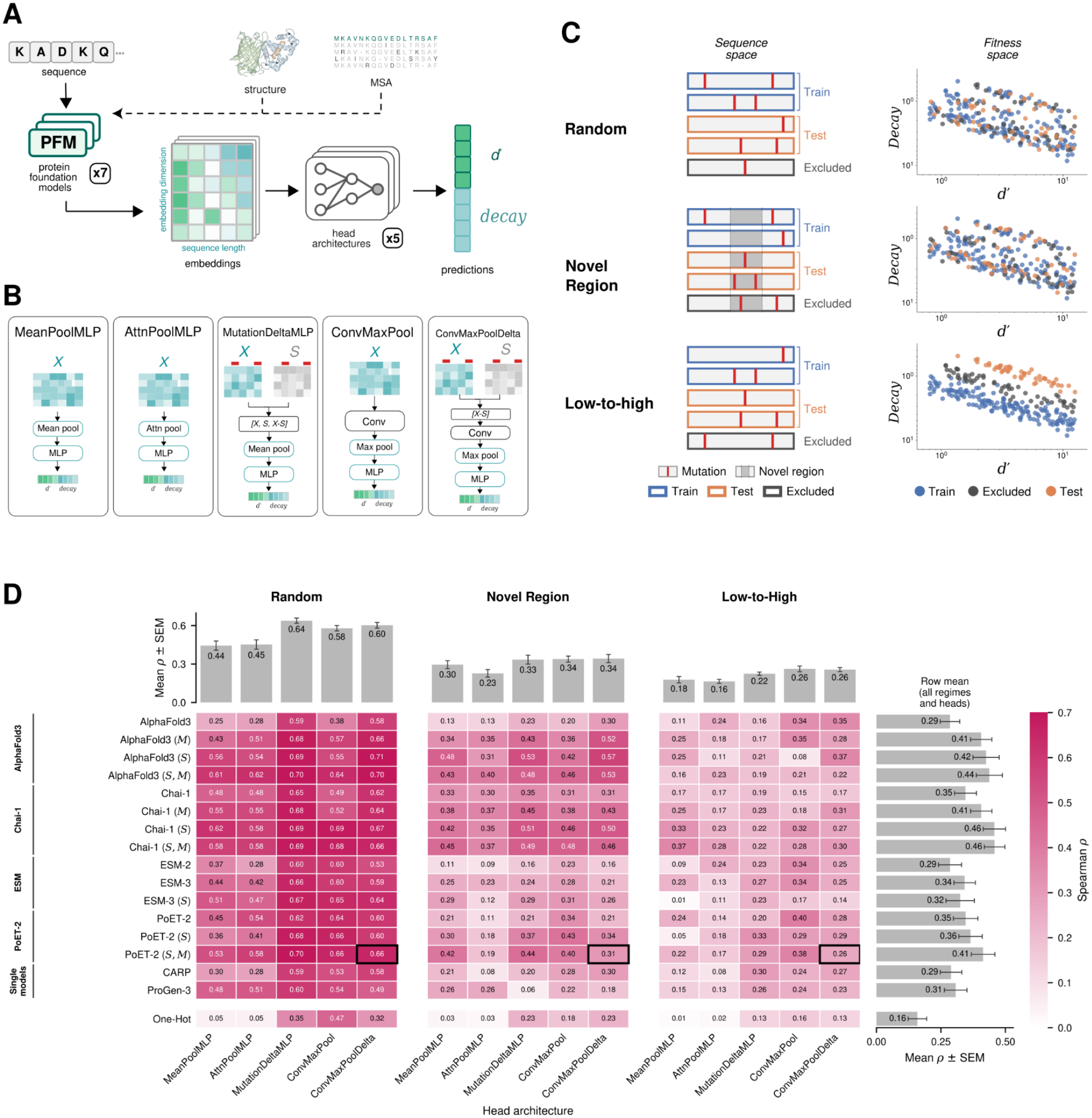
**(A)** The benchmark evaluates all combinations of seven protein foundation models (PFMs) against five regression head architectures. Some PFMs take structure and MSA as conditioning prompts in addition to the sequence. **(B)** The regression head architectures use the PFM sequence embeddings as inputs to predict the *d*′ and *decay* across all APs. Some architectures use the difference between the variant and the scaffold sequence embeddings. **(C)** The three distinct split regimes (random, novel region, low-to-high) place variants into train or test splits based on the mutations in their sequence and relative fitness. **(D)** Mean Spearman correlation (ρ) between predicted and measured values for every embedding-head pair is shown in the heatmap. ρ values are averaged over *d*′ and *decay* across all nAP conditions and over the 5 splits for random and novel region. Column means (top) and row means (right) are shown ± SEM. The rows marked with (S) take structure conditioning, (M) take MSA conditioning, and (S, M) take both. The outlined cell marks the combination chosen for the production model.

Performance drops substantially under both extrapolation regimes relative to the random baseline. Averaged across all model-head combinations, mean Spearman correlation (ρ) between predicted and measured values drops from 0.54 on random splits to 0.31 on novel region splits and 0.22 on low-to-high splits, a fractional decrease of 43% and 60% respectively (Fig. 2D). These correlations are a lower bound on the model’s behaviour as both regimes are constructed to be maximally severe, with one removing an entire sequence region from training and the other placing every test variant above the training distribution in fitness.

The two simpler regression head architectures - MeanPoolMLP and AttnPoolMLP - consistently trail the other three across every split regime. Among the remaining three, no consistent ordering emerges. MutationDeltaMLP, ConvMaxPool and ConvMaxPoolDelta are separated by less than 0.06 mean ρ in every regime, and the head that performs best in-distribution is not the best under either extrapolation regime.

Among the embeddings, all PFM configurations outperform the one-hot baseline (mean ρ=0.16 across head architectures and regimes), verifying the utility of embeddings derived from PFMs. The rankings separate into three tiers: the one-hot baseline at the bottom; every PFM that takes sequence-only input, plus structure-conditioned ESM-3, in a middle band around ρ = 0.29–0.35; and the structure- or MSA-conditioned configurations of AlphaFold-3, Chai-1 and PoET-2 at the top, reaching 0.41–0.46. Without structural or MSA conditioning, the PFMs trained with structure-prediction objectives (AlphaFold and Chai-1) are indistinguishable from the sequence-only PFMs - AlphaFold-3 attains a row mean of 0.29, the same as ESM-2 and CARP and below ProGen-3 at 0.31.

The two generalization regimes—sequence-space extrapolation through novel region splits and fitness-space extrapolation through low-to-high splits—rank models differently from each other. Ranking the PFMs by mean ρ, the ordering on random splits transfers almost intact to novel region splits (Spearman ρ = 0.87 between the two orderings) but not to low-to-high splits (ρ = 0.22, p = 0.42), and the two extrapolation regimes do not predict each other either (ρ = 0.16, p = 0.56). The PFM that performs the best in an in-distribution task (random splits) is therefore indicative of its performance in sequence-space generalization tasks, but not in fitness-space generalization.

A similar effect is observed with conditioning. Within each model family, additional conditioning given in the form of MSA or structure input raises the row mean by +0.26 for AlphaFold-3, +0.14 for PoET-2 and +0.13 for Chai-1 on novel region splits, but only by +0.00 and +0.01 for AlphaFold-3 and PoET-2 on low-to-high splits, with Chai-1 the exception at +0.12. ESM-3 is the one family that gains nothing from conditioning in either regime (+0.01 on novel region, −0.11 on low-to-high). Conditioning seems to help the models less for generalization in fitness-space rather than sequence-space.

Based on the results of the benchmark evaluation, we selected the PoET-2 model with structure and MSA-conditioning combined with the ConvMaxPoolDelta architecture for our production model. Although AlphaFold-3 and Chai-1 (also with structure and MSA conditioning) perform comparably on average, extracting PoET-2 embeddings is substantially cheaper (Appendix Table S3): both structure-prediction models run a folding trunk with multiple recycling passes per sequence, while PoET-2 requires a single forward pass. The ConvMaxPoolDelta architecture was selected as it was one of the best performing head architectures across all three split regimes as evaluated by Spearman correlation. It was chosen over MutationDeltaMLP and ConvMaxPool due to two reasons: it had low mean squared error, and it recovered the true range of measured values faithfully (Appendix Fig. S3).

On random splits, the production model reaches a Spearman correlation of 0.67–0.69 for *d*′ and 0.61–0.65 for *decay* across the four nAP conditions, averaged over five splits. On novel region splits, *d*′ retains a correlation of 0.33–0.37 while *decay* falls to 0.11–0.20. On low-to-high splits, *d*′ reaches 0.29–0.39 and *decay* 0.20–0.24.

### *In silico* Directed Evolution

The *in silico* directed evolution loop was run for four iterations, starting from the measured library of 1,313 variants. Candidates were scored by the sequence-to-function model (PoET-2 (S, M) embeddings, ConvMaxPoolDelta regression head) selected above, trained once on the library and held fixed throughout (Fig. 3A; Methods). In each iteration, the top 5 variants by hypervolume contribution were selected as parents and every possible single-site amino acid substitution was applied to each, generating 40,008 candidate sequences per iteration on average.

**Figure 3:**
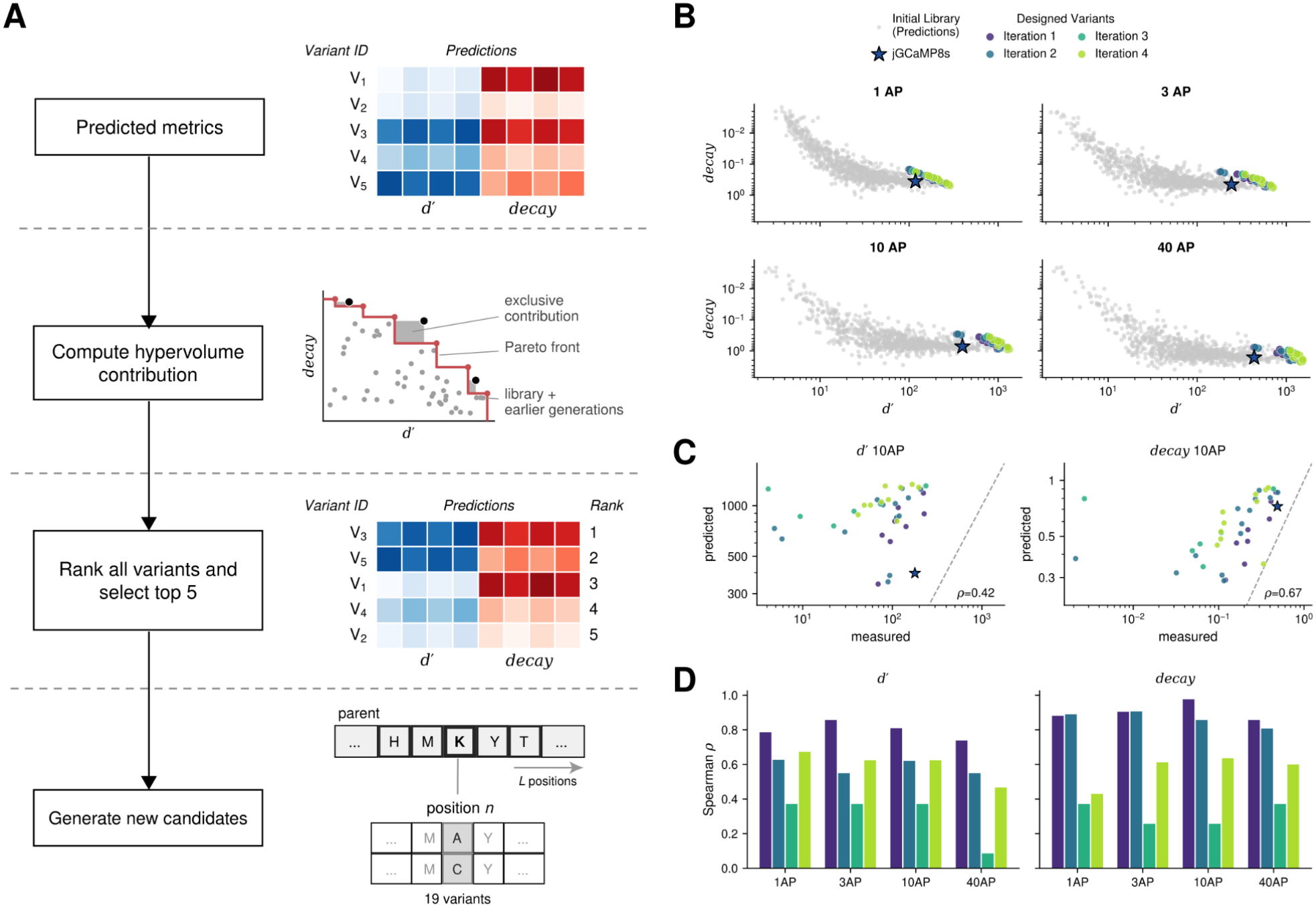
**(A)** Flowchart describing the *in silico* directed evolution process: Predicted functional metrics are used to compute the exclusive hypervolume contribution of all Pareto frontier variants in the combined dataset, which consists of the initial library variants and all variants proposed so far; these are ranked and the top 5 are selected to be parents. New candidates are generated from each parent by exhaustively mutating every residue to all other amino acids **(B)** Predicted *d*′ and *decay* for selected variants (coloured by iteration), along with the same model’s predictions for the initial library (grey), at each action potential (AP) stimulus. **(C)** Predicted values for the screened variants are plotted against their measured values for 10AP. The dashed line represents identity (*y* = *x*) **(D)** Spearman correlations between model predictions and measured values stratified by iteration and AP conditions.

Over these four iterations, the model scored 160,031 unique candidates in total, of which 4,901 lay on the predicted Pareto frontier. From these, 38 variants with the highest exclusive hypervolume contribution were selected for experimental validation: top-8 from iteration 1 and top-10 from iterations 2, 3 and 4. Since each iteration adds a single substitution to its parent, the mutational distance of each design from the measured sequences is determined by the generation it was proposed in. The designed sequences differ from jGCaMP8s by 15 distinct mutations which occur at 14 sites spread across the protein. All but one of the mutations and 11 of the sites are unique to this work compared to the previous campaign that produced jGCaMP8s.

### Screened Variants

The predicted values for the selected variants are shown alongside predictions for the initial library in the fitness space in Fig. 3B, where they lie along the Pareto frontier in the 2-D *decay* vs *d*′ plots at each nAP. These variants were then screened in primary neuronal culture following the same protocol as the original library^7^. The predictions from the model (generated in the *in silico* loop) are correlated with the measured *d*′ at ρ = 0. 59, 0. 49, 0. 42 and 0. 32 for 1, 3, 10 and 40 APs respectively, and with the measured *decay* at ρ = 0. 66, 0. 66, 0. 67 and 0. 62 (10AP shown in Fig. 3C). One of the 38 selected variants had no identifiable cells during the segmentation process, possibly due to misassembly. All results reported are on the 37 that yielded usable measurements (full list in Appendix).

### Designed Variants Performance

A threshold of *d*′_10*AP*_ ≥ 10 was used to define functional sensors (Methods). The vast majority of designed sensors are functional with 33/37 variants passing this threshold (89.2%), compared to 871/1,313 from the initial random mutants library (66.3%) (Fig. 4A).

**Figure 4:**
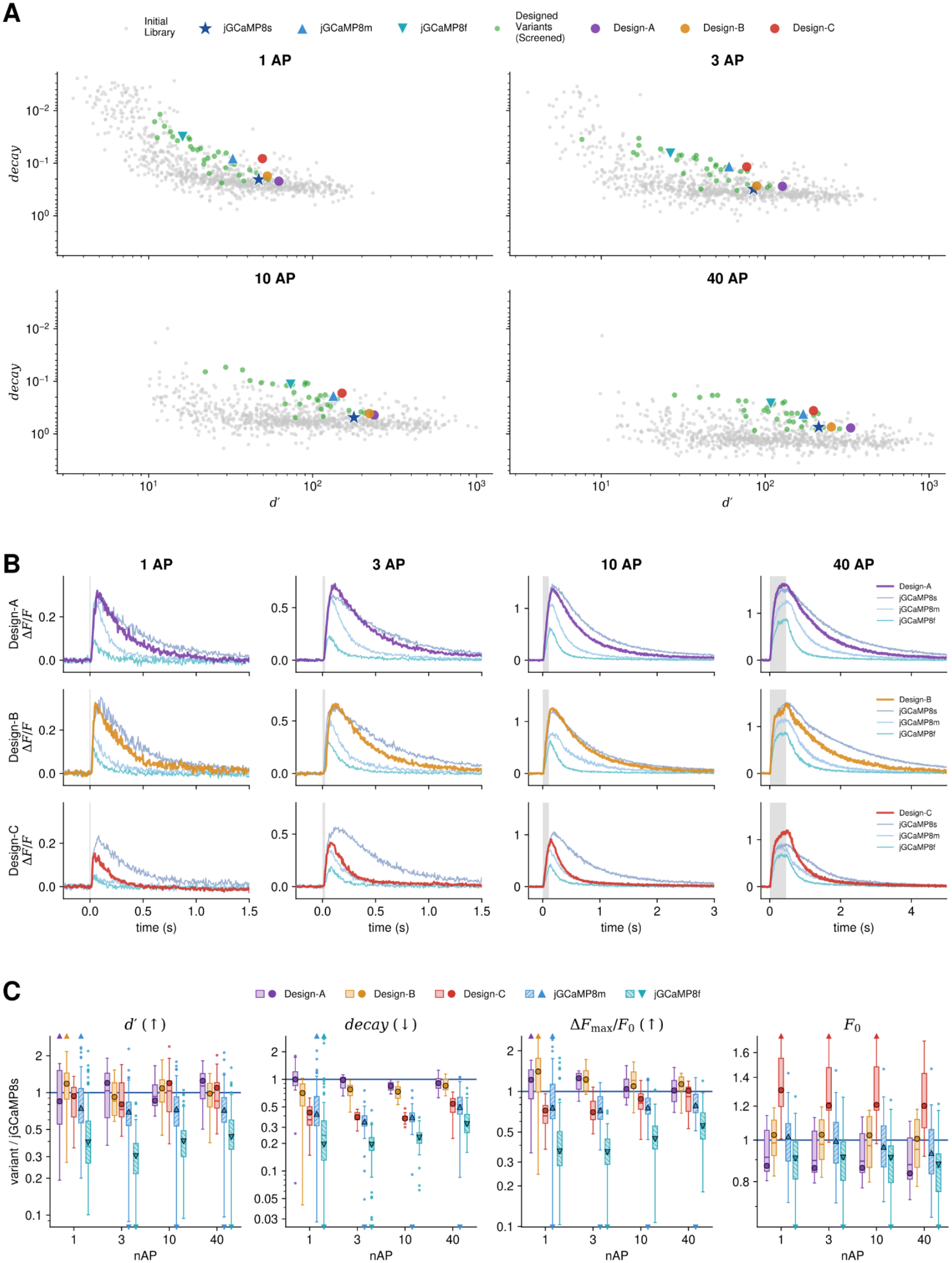
**(A)** Measured *d*′ and *decay* values of the screened variants are plotted alongside the initial library. The three highlighted variants and jGCaMP8s, 8m, 8f control variants are labeled separately. **(B)** Fluorescence response traces of the three highlighted variants across four nAP stimuli. The median trace on a plate is plotted along with same-plate controls jGCaMP8s, 8f, 8m. **(C)** Ratios of *d*′, *decay*’, Δ*F*_*max*_ /*F*_0_, *F*_0_ values to on-plate jGCaMP8s values for the highlighted variants, jGCaMP8f, and jGCaMP8m. The box-and-whiskers represent ratios of individual wells to on-plate jGCaMP8s plate median. The colored markers (legend) show plate-median values (quoted in the text). The arrow indicates the direction of higher fitness.

The Pareto frontier of the sensitivity-kinetics tradeoff (8-dimensional; *d*′ and *decay* at 1, 3, 10, 40 APs) can be recomputed after pooling the initial library with the screened designed variants. Out of the 33 functional sensors, 18 of them lie on the recomputed Pareto frontier (54.5%). For comparison, 106 of the 871 functional library variants (12.2%) lie on the frontier computed over the library alone, and 4 library variants that were previously non-dominated are displaced by the designs in the pooled frontier. The designs therefore compete successfully against the full measured library, including the frontier members they were derived from.

To isolate the contribution of the model from the quality of those starting points, we compare against random mutants of equally high-quality library variants, constructed as described in Methods. Random mutants of library frontier members are non-dominated at a rate of 12.9%, against 57.9% for the designed variants, an enrichment of 4.5× (95% CIs of [2.71, 6.04]). For both designed and random mutants, we only considered variants within a Hamming distance of ≤ 2 from their root parent for this analysis.

### Comparing Designed Variants with jGCaMP8s

We highlight three designed variants - *Design-A* (variant ID 238.254), *Design-B* (238.235) and *Design-C* (238.256) - that are competitive with jGCaMP8s at every stimulus level while occupying different positions on the response–kinetics tradeoff. Fluorescence traces (median across cells with in-plate controls) are reported as Δ*F*_*max*_ /*F*_0_,where Δ*F*_*max*_ is the maximum change in fluorescence upon stimulation, F_0_ is the baseline fluorescence (Fig. 4B) with extracted metrics *d*′, *decay*, and Δ*F*_*max*_ /*F*_0_ in Fig. 4C.

*Design-A, Design-B*, and *Design-C* contain 4, 2, and 3 mutations over jGCaMP8s respectively, with the mutations F228N and S312G being common to all three (Fig. 1A). Three of the four mutation sites (positions 130, 228, 338) are at positions not mutated in any published GCaMP engineering campaign, whereas one (position 420) was previously sampled in the jGCaMP8 campaign^4^.

*Design-B* displays the largest response of the three, with larger response amplitude than jGCaMP8s at every stimulus level (Δ*F*_*max*_ /*F*_0_ 1.09–1.40×) at comparable signal-to-noise (*d*′ 0.92–1.18×), and faster kinetics (*decay* 0.71–0.85×). The variant *Design-A* is similarly responsive (Δ*F*_*max*_ /*F*_0_ 1.02–1.25×; *d*′ 0.85–1.25×) and modestly faster than the control (*decay* 0.85–1.00×). *Design-C* is the fastest of the three, roughly twice as fast as jGCaMP8s at every stimulus level (*decay* 0.37–0.54×), at a slightly lower response amplitude (Δ*F*_*max*_ /*F*_0_ 0.70–1.01×) and comparable signal-to-noise (*d*′ 0.80–1.19×).

jGCaMP8m and jGCaMP8f trade faster kinetics for a lesser response amplitude (Fig. 4C). *Design-C* reaches jGCaMP8m-like kinetics without the cost in response and sensitivity, holding a Δ*F*_*max*_ /*F*_0_ of 0.70-1.01× and *d*′ of 0.80-1.19× of jGCaMP8s. Design-A and Design-B are slower than jGCaMP8m but exceed it in both response amplitude (Δ*F*_*max*_ /*F*_0_ 1.24–1.46× and 1.27–1.46× respectively) and sensitivity (*d*′ 1.21–1.56× and 1.19–1.55×).

These three variants occupy different positions along the tradeoff curve. Rather than representing three instances of a similar kind of improvement, these extend the Pareto frontier in different directions. The acquisition function scores each candidate by its exclusive contribution to the hypervolume so a variant that is only fast and one that is only sensitive can both score highly, while a variant occupying an already-covered region of the fitness space adds little. Optimizing for response alone, or for kinetics alone, would have returned variants clustered at one end of the curve. Defining the objective on the Pareto frontier instead of on each property in isolation therefore produces variants spread across the tradeoff curve.

## Discussion & Future Work

In this work, we developed an *in silico* directed evolution pipeline for engineering fluorescent protein biosensors, specifically applied to optimize GCaMP calcium indicators. This effort spans the collection of a novel dataset, benchmarking models on relevant generalization tasks, design of a multi-objective optimization framework and finally experimental validation of designed sequences.

An important aspect of the ML-guided directed evolution framework is a source of sequence-function data used to train an initial model. Previous GCaMP engineering efforts have focused on mutating specific positions which provides a biased view of the larger sequence-function landscape. To maximize sequence diversity for model training, a library was generated by randomly mutating jGCaMP8s across the entire sequence. Furthermore, the library was generated so that the average sequence contains two substitutions, which makes it possible to identify epistatic interactions between mutations. The function measured for each sequence, response amplitude and decay kinetics, are properties dependent on transitions between conformational states. The sequence-function dataset generated here thus represents a useful resource for the community to develop models for predicting a dynamic function that emerges from allosteric coupling of protein domains.

Using this dataset, we performed a comprehensive benchmark of seven protein foundation models paired with five regression heads which are evaluated on the protein engineering-relevant tasks of sequence- and fitness-space extrapolation. Notably, the two generalization regimes rank models differently. Structure- and MSA-conditioning mitigate the performance drop for the novel region splits: both types of conditioning provide information about the functional effects of held-out region mutations through either structural contacts or evolutionary information. However, in the low-to-high splits, neither provides the missing information necessary for generalization to the test set. Structural templates carry only a single conformational state which is uninformative for a function that depends on multiple states. Relatedly, an MSA informs about calmodulin and the fluorescent protein in isolation rather than about the engineered coupling between them. Similar trends might hold for other proteins where function depends on the coupling between multiple domains, which is a case that existing fitness benchmarks do not cover. The library and the three-regime evaluation together can thus be used by the wider machine learning community as a benchmark for non-native protein function under engineering-relevant settings.

We use an iterative multi-objective optimization framework (*in silico* directed evolution) where variants are selected to extend the Pareto frontier of the *d*′ and *decay* tradeoff across four AP trains. In this work, we focused on an objective with only *d*′ and *decay* alone, leaving properties such as baseline brightness, photostability and expression unrepresented. However, modeling these additional features would enable finer control of the functional properties of the generated variants.

Within the *in silico* loop, candidates are generated by single amino acid substitutions of all sites in a parent variant. While this method is an effective strategy to generate new variants, it is limited to protein sequences of the same length, placing insertions and deletions outside the search space. It also cannot propose large-scale changes, such as replacing an entire segment of the protein like the peptide replacement that resulted in jGCaMP8s - a change that produced significant improvements in its function. Introducing more nuanced sampling methods such as the use of generative models would be a principled method to apply larger-scale changes. When considering such sequences that are farther away from the training data, the predictions become less reliable. Our measured correlations for the designed sequences indicate that the model is still informative through four iterations, but to make larger jumps in sequence space, an estimate of the model’s uncertainty for its predictions would be a useful metric to filter out low-confidence predictions. Enhancing the predictor with calibrated uncertainty estimates would also let the acquisition weigh predicted improvement against model confidence, making the search tunable between conservative and exploratory selection.

The efficiency of a directed evolution campaign can be improved by accelerating the time between iterations, increasing the number of unique sequences that can be assayed, or by assaying sequences that are more likely to exhibit increased functionality. When a measurement is slow and difficult to scale, as is the case for testing biosensors in cultured neurons, deciding which sequences to commit experimental resources towards is critically important. Of the 37 designs that were tested, 33 meet the functional-sensor threshold and 18 are on the Pareto frontier. The sequence-to-function model’s performance on these sequences matched the benchmarked random split performance on *decay* (ρ = 0.62–0.67 vs 0.61–0.65), and on average better than its low-to-high split performance for *d*′ (ρ = 0.32–0.59 vs. 0.29–0.39). Against a comparable set of randomly mutated sequences, the designs are non-dominated at 4.5× the rate (CIs: [2.71, 6.04]). Since the control is matched on parent quality, this difference is attributable to the selection in the *in silico* directed evolution process. Over successive rounds of ML-guided directed evolution, this method has the potential to yield substantial gains in sensor performance while maintaining diverse functional profiles.

We highlighted three of the designed variants that are competitive with jGCaMP8s at every stimulus level and occupy different points on the tradeoff curve: one with a larger response and moderately faster kinetics, one matching the control on response with slightly faster kinetics, and one with roughly twice as fast decay at a slightly smaller response. Our framework successfully produces variants that span the Pareto frontier and are suited to a range of experimental requirements. We anticipate this framework will be broadly useful when applied to other biosensors that require optimal performance along multiple dimensions of function.

## Methods

### Molecular Biology

#### Library Generation

Mutated sequences were generated using synthesized oligonucleotides and nicking mutagenesis. Briefly, this method works by selective degradation of one strand of plasmid DNA, annealing of a mutation encoding oligonucleotide primer, and polymerase extension from the mutagenic primer restoring double stranded DNA. This is followed by selective degradation and synthesis of the opposite strand to fully incorporate the mutation. DNA oligonucleotides were designed with NNK or NNS codons at each amino acid position of jGCaMP8s. Two successive rounds of nicking mutagenesis were carried out to generate a library with ~2 mutations per gene. Specific methods for each step were followed as in Mighell et al^25^.

#### Variant Cloning

Sequences encoding predicted variants were synthesized (Genscript) and assembled into the pre-digested screening backbone using HiFi assembly (New England Biolabs). Resulting transformations into NEBStable (New England Biolabs) were prepared in the same way as the library.

### Dataset

#### Collection

The dataset consists of 1,313 unique sequences from random mutagenesis using the jGCaMP8s sensor as the scaffold^4^. The library is mostly double mutants (850 variants), with some single (360 variants) and higher-order variants (92 variants with 3 and 11 variants with 4 mutations) (Appendix Fig. S2). Each variant is screened across multiple wells in a neuronal culture-based assay^7^ for its fluorescence response to trains of 1, 3, 10 & 40 action potentials (APs). Briefly, colonies from the library were picked, prepped, and electroporated in a 96-well format into primary rat neurons. Neurons were allowed to express sensor variants for 12-14 days before imaging. For imaging, a field electrode is placed in each well and field stimulations (83 Hz) are applied to elicit 1, 3, 10, and 40 action potentials. The responses of the variants were recorded via high speed fluorescence imaging using an sCMOS camera (ORCA-Fusion, Hamamatsu) at 182 fps. Excitation was provided by a Spectra III light engine (Lumencor) filtered through a 470/40 nm bandpass excitation filter, directed to sample with a 510 nm long-pass dichroic mirror, and emission collected through a 525/50 nm bandpass filter. The mapping of variant sequence to variant ID was determined from PacBio amplicon sequencing from the arrayed DNA for each variant.

#### Trace Processing

From the movies of each well, individual cells are segmented using Cellpose^26^, and their traces over time are extracted. For each cell trace, we define *f*_*raw*_ as the raw fluorescence value of the trace. The background fluorescence is computed as the 1-percentile of all pixel values in a given well (*f*_*bg*_), and subtracted from the fluorescence traces (*f* = *f*_*raw*_ − *f*_*bg*_). The baseline fluorescence of a trace is defined as the mean of the 20 frames immediately before stimulus 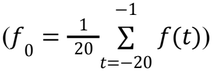, where *f*(*t*) represents its value at some time *t*, and stimulus onset is at *t* = 0). The response trace for each cell is computed as 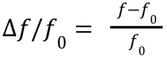.

Since individual cell traces are noisy, we aggregate them to get more reliable metrics. For each variant, within a given well, we compute the median response trace over each time point across all identified cells 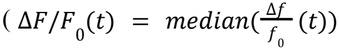 where *N* is the number of cells). We have four AP trains for each well, and multiple wells per variant. Each of these response traces (forming one well and AP train combination) is henceforth referred to as a *well trace*.

#### Metric Computation

We compute all metrics separately for each AP train. The metrics that we extract are defined as follows:

- *F*_0_: the baseline fluorescence for the well; computed as the median of the cell baseline fluorescence values (*f*_0_). All other metrics were computed from the well- trace.
- Δ*F*_*max*_ /*F*_0_ : the peak response amplitude; computed as the difference between the baseline and maximum fluorescence value, divided by the baseline

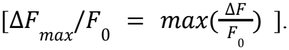
- *d*′: the sensitivity; computed as the response amplitude divided by the baseline noise level (standard deviation of the 20 frames before onset of stimulus)

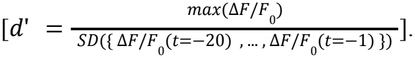
- *decay*: the half-decay time; computed as the time for the response to decrease to half of its peak value.

When quoting average statistics, the median metrics (median across all wells of a given variant; computed separately for each AP train) are taken to represent a single variant. All labels are log-transformed, as both metrics span several orders of magnitude across the library.

### Embeddings from protein models

Protein language models (PLMs) model represent each position in a sequence as a vector of numbers — its embedding. We can thus encode a protein sequence by passing it through the model and extracting its internal representations, resulting in a (*L* × *D*) matrix for each sequence where *L* is the sequence length and *D* is the dimension of the model’s per-residue representation. We extract these representations for every protein - both measured and proposed - from the final layer of the frozen PLM, and use these as input to the regression head.

### Model architecture

A sequence-to-function model is used to generate predictions for *d*′ and *decay* at 1, 3, 10 & 40 APs, each treated as an individual label (8 total) for the input sequence and log-transformed during training. The model takes the (*L* × *D*) embedding matrix of a variant and a regression head reduces it to these eight values.

Some heads operate on the variant’s embedding directly, and others on its scaffold-relative difference. For the scaffold sequence *S*_*w*_ and a variant sequence *S*_*v*_, this is *X*_*v*_ = *E*(*S*_*v*_) − *E*(*S*_*w*_), which we call the *delta embedding*. A variant differs from the scaffold at only a few of its 422 positions, so *E*(*S*_*v*_) alone is dominated by the shared scaffold; the difference removes that common background and leaves what the mutations changed.

### Benchmark of PFMs and Model Architectures

We benchmark seven protein foundation models, grouped by training objective and input modality into three classes. Protein language models are trained on sequences alone: ESM-2^27^, a transformer with masked language modelling; CARP^28^, a CNN with the same objective; and ProGen3^29^, a sparse mixture-of-experts autoregressive model. Multimodal models extend language modelling with further modalities at training or inference: ESM-3^30^, which jointly models sequence, structure and functional annotations, and PoET-2^31^, which is retrieval-augmented and conditions on homologous sequences and structures. Structure prediction models are trained to predict 3D structure, and their internal representations carry information useful for downstream tasks: we use AlphaFold-3^32^ and Chai-1^33^. A one-hot encoding of the sequence is included as a baseline^34^. Model sizes and embedding dimensions are given in Table S3. This grouping follows common convention rather than a strict taxonomy, but it organizes the models by the form of information they encode and the conditioning they accept, which is what our comparison turns on.

Several of these models also accept structural or homology conditioning prompts in the form of structure templates or multiple sequence alignments (MSAs). The structural input is the jGCaMP8.410.80 crystal structure^4^ (PDB 7ST4, chain A), with residues at that variant’s mutated positions masked so the model receives the variant residue identity in the sequence track but no corresponding structural input. The homology input is a single MSA computed with ColabFold^35^ on the scaffold sequence, with its first row replaced by the variant sequence at inference. Each model is evaluated with structure and MSA conditioning where supported, giving 17 model–conditioning combinations in total. Embedding extraction methodology is detailed in the Appendix.

Each representation is paired with five different regression heads, each of which differ in their internal computations and whether they use delta embeddings: **MeanPoolMLP**, which averages over positions; **AttnPoolMLP**, which replaces the average with a learned weighted mean; **ConvMaxPool**, which convolves along the sequence and max-pools, detecting local patterns wherever they occur^22^; **MutationDeltaMLP**, which reads the delta embedding at mutated positions only, alongside the variant and scaffold embeddings there^34^; and **ConvMaxPoolDelta**, which applies the ConvMaxPool architecture to the delta embedding across the whole sequence. Full architectures and hyperparameters are in Appendix. All PFM weights are frozen and representations are taken from the final layer. Every representation–head pair is evaluated under the three split regimes described below.

### Split Regimes

We evaluate models under two extrapolation regimes alongside a random baseline, following the split constructions introduced in prior protein fitness benchmarks^22,23,36,37^ and illustrated in Figure 2C.

#### Random splits

Variants are chosen at random to be part of the test set. 5 such splits are created, with 80% of the variants allocated to train, 5% allocated to test, and the remaining 15% excluded from the splits to match the train/test sizes of the remaining two split regimes (described below).

#### Novel region splits

To test for generalization to regions of the sequence that are absent from training data, we construct novel region splits^22,36^. A subsequence (contiguous positions) of the protein sequence is first chosen. Any variants with mutations in this subsequence are added to the test set, and those with no mutations there are added to the train set. The variants with mutations both in the subsequence and outside it are excluded from the split. We construct 5 such splits with different chosen subsequences (Appendix Fig. S4).

#### Low-to-high splits

To test generalization to variants with higher function values (“high-fitness” variants), we design low-to-high splits^23^. Variants are ranked on each metric independently, and the average rank over these metrics is used to rank metrics from low to high fitness scores. The top 5% of variants were added to the test set, and the bottom 80% were added to the train set. The 15% in between the two was excluded from the splits to ensure that the test is unambiguously out-of-distribution for the models. There is only one low-to-high split.

The sizes of the splits are tabulated in Table S1.

### Model Training

A model here refers to a combination of a regression head architecture and a PFM. The weights of PFM are frozen and embeddings are extracted from it. Only the weights of the regression head are fit during training. Heads predict the log-transformed values of the eight metrics jointly. Mean squared error (MSE) loss is used between the predicted and ground truth values.

Since each variant has been measured in multiple wells, we have multiple rows of ground truth labels for a given protein sequence. For the models trained for the benchmark, we use the median label value for each variant across all wells. For the production model that is trained for the *in silico* directed evolution, however, we use data from all the wells. Note that each variant outputs a single value at inference time since there is no well-metadata input to the model.

Training uses the Adam optimizer^38^ at a learning rate of 10^−4^, batch size of 1024, gradient clipping at norm 1.0 and dropout 0.3, for up to 2000 epochs with early stopping on validation loss at 250 epochs. For each training run, four models were trained on random 90/10 train/validation partitions of the training data. The model from each of these four folds is used as part of a deep ensemble^39^, and their mean value is taken as the output.

To select the hyperparameters for each of the PFM-regression head combinations, a coarse hyperparameter sweep was run across three capacity-matched (parameter count) tiers: small at 2 million, medium at 5 million, and large at 14 million parameters. The best performing one was selected as the highest validation Spearman correlation version when trained on a random split. This selected setting is then used for every split and every regime.

### Selected Model

We select the configuration used for the design loop on the basis of the benchmark (Results): PoET-2 embeddings conditioned on both the scaffold structure and the scaffold MSA, paired with the ConvMaxPoolDelta head. This pairing performs strongly across all three split regimes. The structure-prediction models are competitive, but extracting their representations is substantially more expensive. The loop scores on the order of tens of thousands of candidates per iteration, requiring us to consider the compute time for the model. PoET-2 is the smallest of the conditioned models evaluated and produces embeddings at a fraction of the compute time (Appendix Table S1). The selected model is trained once on the measured library and held fixed thereafter. Since the head reads delta embeddings, every scored sequence must match the scaffold in length, so the loop is restricted to point mutants.

### Acquisition function

The function of a variant is defined by its *d*′ and *decay* values at 1, 3, 10, & 40 APs, so each variant occupies a point in an 8-dimensional fitness space. Since a larger *d*′ and a shorter *decay* are both preferable, we orient the axes so that a larger value is always better, negating *decay*. One variant is then said to dominate another if it is at least as good on all eight measures and strictly better on at least one. The set of all non-dominated variants form the *Pareto frontier* - these are the variants that offer the optimal tradeoff in properties.

The volume bounded by the Pareto frontier in the 8-dimensional fitness space is known as the “*hypervolume*”, and is measured relative to a reference point fixed at the minimum observed value along each axis in the training data. If a new variant is added to the dataset and is not dominated by the existing Pareto frontier variants, it improves the hypervolume. Our goal is to increase the hypervolume of our set. To do so, we calculate an acquisition function value for the proposed variants. For each iteration of variants, we recompute the hypervolume of the pooled dataset that includes the base dataset, all previously proposed variants, and the new iteration of proposed variants. The exclusive contribution of each individual variant to the hypervolume is then taken to be its acquisition function value. This quantity can thus be used to select the best variants from a given dataset - variants that improve the frontier the most.

### In-silico Directed Evolution

We develop an in-silico directed evolution loop using predictions from the sequence-to-function model. Since predicting variant function is inexpensive, each iteration enumerates every single-site substitution of each parent, giving child variants that differ from their parent by one substitution: 19 substitutions at each of the 422 positions for 5 parent variants result in 40,090 candidates per iteration (before deduplication). The function of these child variants is then predicted by the sequence-to-function model. From these predicted values, the exclusive hypervolume contribution of each child variant is computed against the accumulated set of the measured library and all candidates proposed in previous iterations.

Candidates were first filtered by a gate on their predicted 1 AP response, corresponding to measured-space thresholds of d′ ≥ 90 and decay ≥ 0.135 s. The thresholds were mapped to the model’s prediction scale by matching library percentiles at iteration 0 and held fixed thereafter. Among the variants passing the gate that had not already served as a parent, the five with the largest exclusive hypervolume contribution became the parents of the next iteration. The same gate was applied when ranking candidates for synthesis.The top-5 variants across all candidates proposed so far are then selected to be parents for the next generation. We run this process for 4 iterations starting from the base dataset of 1,313 GCaMP variants.

### Experimental Validation

From each iteration of the in-silico directed optimization, the top-10 variants were selected for experimental validation. 38 of these designed variants were screened in a neuronal culture assay following the same protocol as the initial dataset, with 1 variant being dropped during preprocessing as it had no identifiable cells in the screen, possibly due to misassembly. Control variants— jGCaMP8s, jGCaMP8m, and jGCaMP8f—were also screened alongside the designed variants to serve as in-plate comparisons. For downstream analysis, a threshold of *d*′_10*AP*_ ≥ 10 was applied to filter out non-functional variants where the signal is dominated by noise.

### Enrichment ratio computation

The utility of an ML-guided directed evolution process over random mutagenesis can be computed using the initial library, which serves as a clean control set since it has closely-related random mutants. All the designed variants are derived from 5 parent variants in the initial library. For a comparison between designed variants and random mutagenesis, we can use the library variants that are closely-related to these parents. We want to answer the question: starting from an elite (Pareto frontier) variant, can random mutagenesis generate child variants of similar fitness as the ML-designed ones? We can compute an enrichment ratio as the rate at which a designed variant is non-dominated divided by the rate at which a random mutant derived from similarly-elite parents is non-dominated.

To calculate the rate for the control arm, we compute the chance of non-domination for the closely-related variants of a Pareto frontier variant, which are defined as variants within a Hamming distance of *d* ≤ 2. These closely-related variants serve as analogues for “child” variants derived by random mutagenesis of the Pareto frontier variant, which serves as an elite “parent”. Each child variant is tested against a background consisting of the initial dataset with all of its siblings removed but the parent retained, so that it does not compete with the other children of the same parent but must still improve upon the parent it derives from. The clique removal is performed separately for each parent, and the control rate is then the pooled fraction of all parent–child pairs in which the child is non-dominated against its background.

The same procedure is applied to the designed variants: each design within *d* ≤ 2 of its root parent is tested against the initial dataset with the *d* ≤ 2 clique of its root parent removed and the root retained, matching the removal applied in the control arm. This restricts the design arm to the designs within *d* ≤ 2 of the library variant the loop started from. Since the library consists of mostly double mutants, we use the *d* ≤ 2 threshold because this is the radius at which the control arm has the most data. At larger *d*, the background ceases to consist of only close relatives of the parent and approaches the full dataset size.

## Acknowledgements

Many thanks to Deepika Walpita and Phuong Nguyen (Janelia Primary Cell Culture Shared Resource) and the GENIE Steering Committee, currently composed of: Josh Dudman, Vivek Jayaraman, Wyatt Korff, Eric Schreiter, Hari Shroff, and Alison Tebo

## Appendix

### Dataset

**Figure S1:**
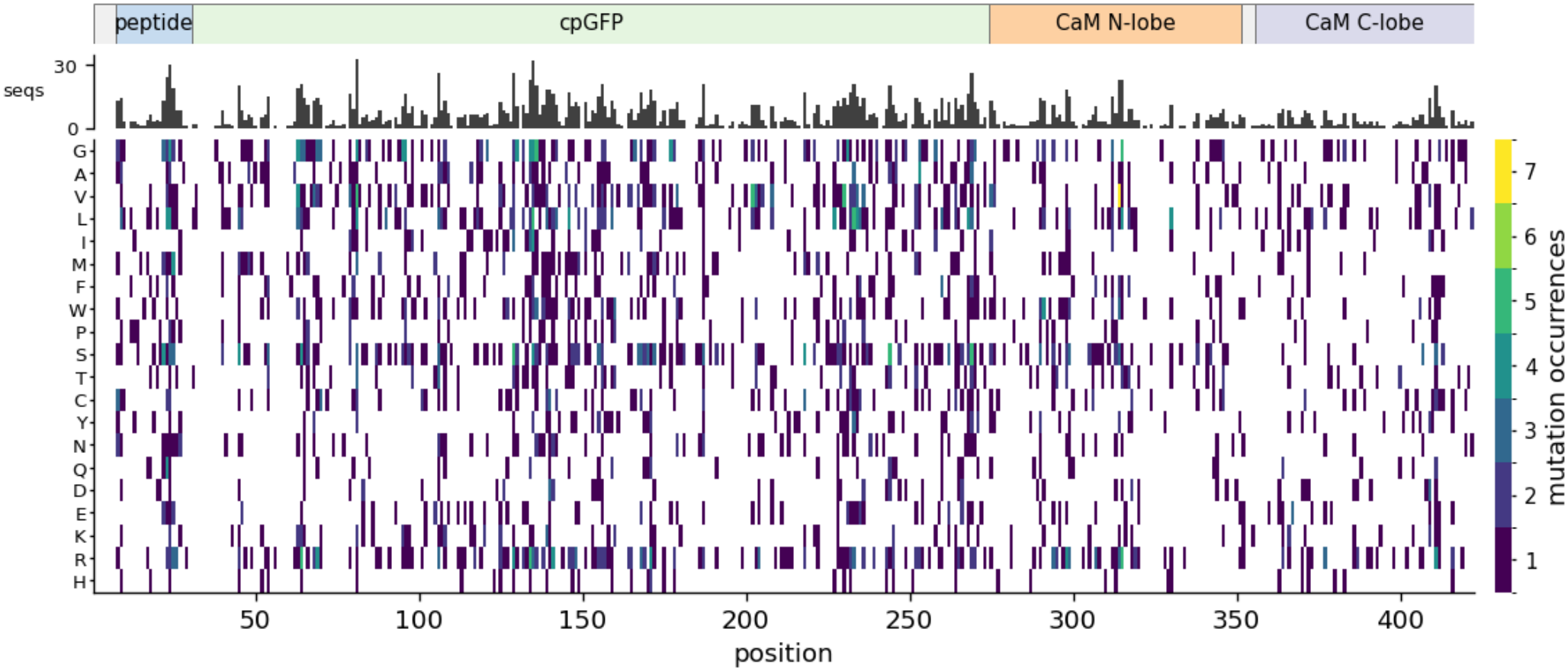
Number of variants with mutations at residue positions in the initial dataset is plotted. The domains of GCaMP are annotated at the top of the plot

**Figure S2:**
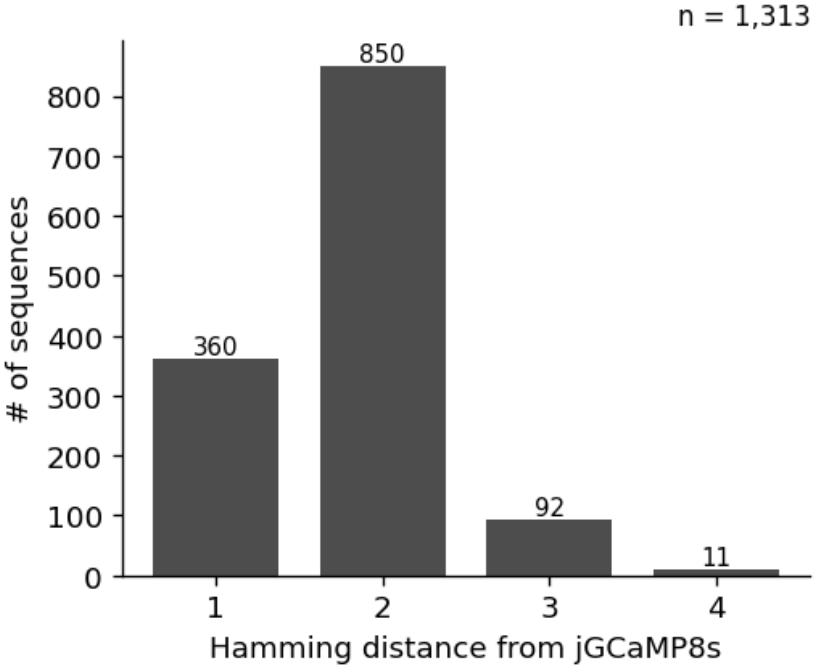
Hamming distance from jGCaMP8s for all sequences in the initial dataset. The dataset comprises mostly double mutants with a smaller number of single, 3- and 4-mutants.

#### Benchmark Data Splits

**Table S1:** Dataset split sizes for the three split regimes in the PFM-regression head benchmark.

| **Split Strategy** | **Train Variants** | **Test Variants** | **Excluded Variants** | **No. of Splits** |
|---|---|---|---|---|
| Random | 1051 | 66 | 197 | 5 |
| Novel Region | 963 ± 20.8 | 70.4 ± 1.2 | 280.6 ± 20.3 | 5 |
| Low-to-high | 1059 | 66 | 189 | 1 |

#### Regression Head Architectures

We benchmark five head architectures in total (Fig. 2B)^24^. The input to each head is the per-residue embedding of a variant *H*_*mut*_ ∈ ℝ^*L* ×*D*^ where *L* = 422 is the sequence length and *D* is the embedding dimension of the PFM. The output is an 8-dimensional vector with one prediction per label (*d*′ and *decay* at 1, 3, 10, and 40 AP). Additionally, three heads use the embedding of the scaffold jGCaMP8s (*H*_*wt*_) as a reference point. Labels are log-transformed (ln) since their values span several orders of magnitude. All heads use ReLU activations, Xavier uniform initialization, and a dropout of 0.3, and are trained with mean squared error (MSE) loss.

##### Model Descriptions

###### MeanPoolMLP

The simplest baseline. *H*_*mut*_ is averaged across positions into a single D-dimensional vector, which is passed through an MLP with two hidden layers of widths [*h*1, *h*2]. This head discards positional information entirely and assumes that the labels can be predicted from average embedding properties alone.

###### AttnPoolMLP

A learned-pooling variant of MeanPoolMLP. A position-wise scorer, *Linear*(*D, aa*) → *tanh* → *Linear*(*a*, 1), assigns a logit to each position, and a softmax over the sequence axis converts these logits into pooling weights. The weighted sum of the residue embeddings is then fed through the same 2-layer MLP as in MeanPoolMLP. This lets the head weight a sparse subset of function-relevant residues more heavily than the rest.

###### MutationDeltaMLP

A scaffold-relative head that operates only at mutated positions. At each mutation site p_i_, the variant and scaffold embeddings are gathered and concatenated with their difference [*H*_*mut*_, *H*_*wt*_, *H*_*mut*_ − *H*_*wt*_], giving a 3-dimensional feature per site. These per-site features are projected to *h* dimensions with shared weights, the projections are mean-aggregated over the mutation sites, and the result is passed through an MLP with two hidden layers of width *h*. This isolates the perturbation introduced by each mutation from the scaffold context. Site- and mutation-specific encodings have been used as features for fitness regression in prior works^34^. This head architecture extends this idea to learned PFM embeddings.

###### ConvMaxPool

A local motif detector model. A Conv1d(D → f, k=5, no padding) with ReLU is applied along the sequence axis, followed by a position-wise *Linear*(*f, h*), a global max-pool over positions, and a single hidden layer *Linear*(*h, h*) with ReLU. Max-pooling selects the strongest motif activation along the protein sequence dimension, enabling the head to attend to salient local patterns rather than position-resolved aggregation. This closely follows the convolutional model used in Shanehsazzadeh et al.^40^ and also used as a baseline in Dallago et al.^22^.

###### ConvMaxPoolDelta

This is identical to ConvMaxPool except for two changes. First, the input to the model is modified: the variant’s embedding minus the scaffold’s embedding (jGCaMP8s) is given as input instead of the raw embedding ( Δ*H* = *H*_*mut*_ − *H*_*wt*_). Second, a LayerNorm is applied to the pooled vector before the post-pool Linear layer. The input used here is similar to that of MutationDeltaMLP, except that only the difference embedding is used. For point mutants, the raw embedding is dominated by the background which gets picked up in the max-pooling layer, and the delta embedding attenuates this background.

##### Hyperparameters

For each pair of head and embedding, the head capacity was selected from three parameter-matched tiers. Since the exact parameter counts vary depending on the embedding dimension D, we report the counts for the embedding dimension D = 1536: low at ≈ 2M, medium at ≈ 5M, high at ≈ 14M. The searched dimensions were (*h*_1_, *h*_2_) for MeanPoolMLP and AttnPoolMLP, *h* for MutationDeltaMLP, and (*f, h*) for ConvMaxPool and ConvMaxPoolDelta. ConvMaxPoolDelta was searched over the same three (*f, h*) settings as ConvMaxPool but tuned independently. All the other architectural hyperparameters were held fixed. These are: the attention scorer hidden dimension for AttnPoolMLP at 256, the convolution kernel size for ConvMaxPool and ConvMaxPoolDelta at 5, the post-pooling MLP depth for MutationDeltaMLP at 2 layers, and a single post-pooling layer for ConvMaxPoolDelta. The tier with the highest validation Spearman correlation, averaged over the 4 cross-validation folds on split 0 of the random regime, was selected and then used for all splits and regimes. Training-specific hyperparameters were not varied. The chosen hyperparameters are tabulated in Table S2.

**Table S2:** Chosen parameter counts for the five head architectures (at D = 1,536) for the most frequently selected configuration.

| **Regression Head** | **No. of Parameters** |
|---|---|
| MeanPoolMLP | 14.7M |
| AttnPoolMLP | 15.1M |
| MutationDeltaMLP | 14.7M |
| ConvMaxPool | 5.5M |
| ConvMaxPoolDelta | 5.5M |

##### Additional Evaluation Metrics

**Figure S3:**
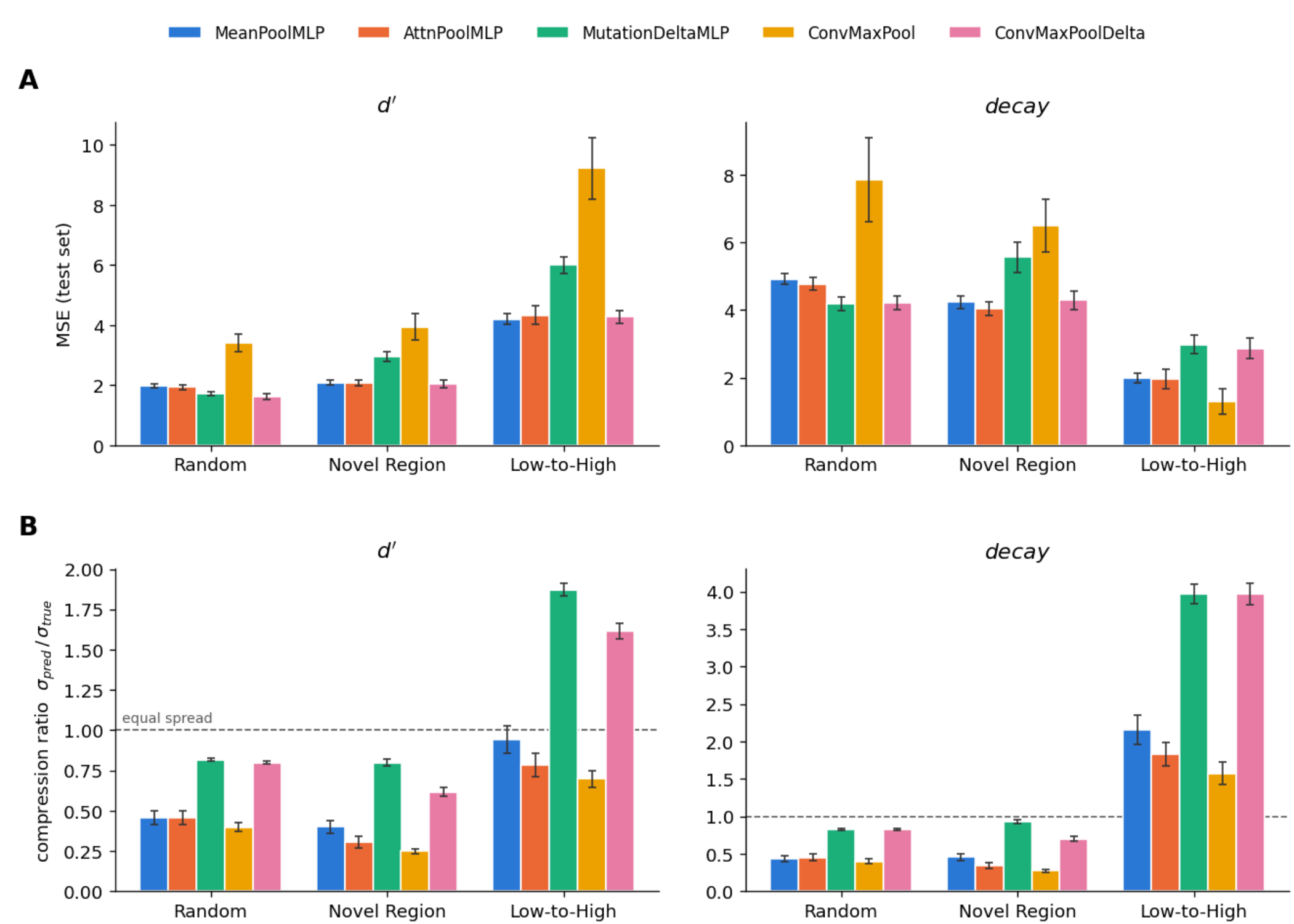
**(A)** Average mean squared error between the predictions and ground truth is plotted for all regression head architectures across the three split regimes **(B)** Average compression ratios - standard deviation of the predictions divided by standard deviation of ground truths 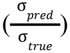- is plotted for all regression head architectures across the three split regimes

#### Protein Foundation Models

##### Embedding Extraction

For all models, we extract per-residue hidden states from a single forward pass with frozen weights using the final layer representations^24^. No pooling is applied at extraction time. Special tokens introduced by tokenizers and any padding are stripped so that each cached representation has shape (*D, L*) matching the variant sequence length L = 422. Representations are subsequently normalized using a common global transform to bring the overall mean to 0 and standard deviation to 1. This is done in order to bring all embeddings maintain the same initializations across the various PFMs.

Configurations that use structural or MSA conditioning share two fixed inputs across all variants: the jGCaMP8.410.80 scaffold crystal structure (PDB 7st4, chain A) for structure, and a consensus MSA for sequence homology. The MSA was computed using ColabFold^41^ on the consensus sequence which is also the scaffold for the dataset - jGCaMP8s^4^. During inference, the scaffold sequence in the first row of the MSA is replaced by the variant sequence. The structural and homology context are otherwise identical across variants. For structural inputs, residues at mutated positions are masked so that the model receives the variant amino acid identity at those positions in the sequence input track but no corresponding structural input.

###### ESM-2

Layer 33 representations are extracted. BOS and EOS tokens are stripped after extraction.

###### CARP

The final convolutional block output is used. CARP introduces no special tokens.

###### ProGen3

Final hidden state. The tokenizer wraps each sequence as ‘<bos> 1 AA_1_ … AA_*L*_ 2 <eos>’, so per-residue activations are sliced from positions [2, 2+*L*).

###### ESM-3

Post-trunk embeddings exposed via the ESM-3 API using the flag to return embeddings alongside logits. We evaluate two configurations: (i) sequence-only, with only the sequence track populated and (ii) sequence plus scaffold structure, where the scaffold’s atom37 coordinates are passed alongside the sequence with NaN-masking at mutated positions and at residues unresolved in the PDB. ESM-3 internally maps NaN positions to its structure mask token.

###### PoET-2

The final decoder block representations are used. PoET-2’s decoder is conditioned on an “encoder prompt” of homolog sequences and/or an inverse-folding query (IFQ) carrying backbone coordinates; the same model produces sequence-only outputs when the prompt is empty. We evaluate four prompt configurations: (i) empty; (ii) homologs sampled from the scaffold MSA via PoET-2’s MSASampler with default settings (iii) IFQ built from the scaffold PDB; (iv) IFQ and the sampled homologs. For the IFQ, the scaffold’s chromophore (CRO, encoded as a single fused residue in the PDB) is expanded back to three NaN-coord residues so the IFQ length matches the unfused variant length, and the IFQ sequence is fully masked so the model receives only geometry.

###### AlphaFold-3

The post-trunk single-track representations after 10 recycles are used. The conditioning for structure and MSA is supplied externally. AlphaFold-3 performs no MSA or template search at extraction time for compute efficiency. We evaluate four configurations: (i) no conditioning; (ii) scaffold MSA in a3m format with the query row replaced by the variant sequence during inference; (iii) scaffold mmCIF as a single template, with mutated positions removed from the template (iv) both scaffold structure and MSA.

###### Chai-1

The token-single trunk representations after 3 trunk recycles are used. Chai-1 uses ESM-2 input embeddings as part of its standard stack. We evaluate four configurations analogous to AlphaFold-3: (i) no conditioning, (ii) scaffold MSA with query-row swap, (iii) scaffold mmCIF as template, and (iv) both.

###### One-hot

This is our most simple baseline: a 20-channel binary indicator over the natural amino acids.

##### Compute Time Benchmark

To benchmark the compute time of each PFM, each configuration was timed through the same per-sequence function used to generate its embeddings. A single NVIDIA L4 GPU node was used. Model loading and shared conditioning assets were timed separately but not included here. Two warmup passes were discarded as well. To compute the time given in Table S3, we run each model (except AlphaFold, Chai-1, and ESM-3 with a batch size of 1 due to memory limitations) at 3 batch sizes - 1, 8, and 32; the average time per-sequence is computed from these three runs and the best one is selected to represent that model. This is the value plotted in Table S3.

**Table S3:**
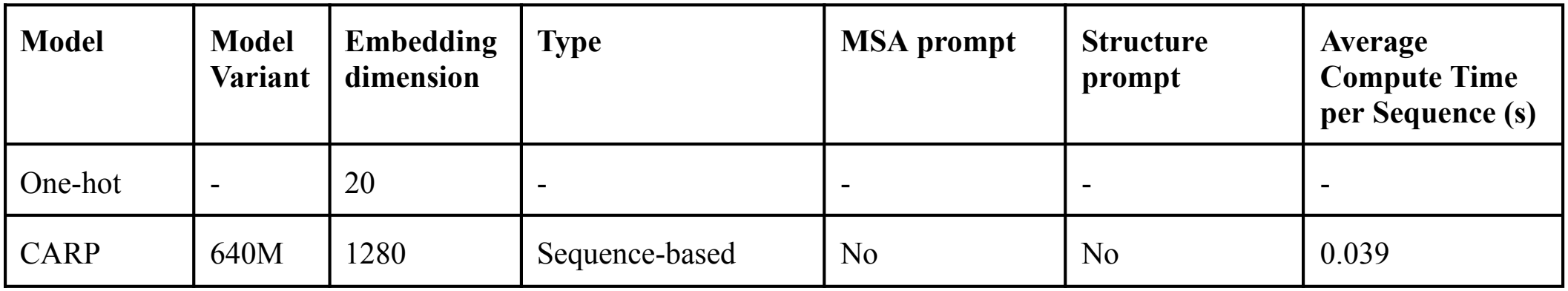
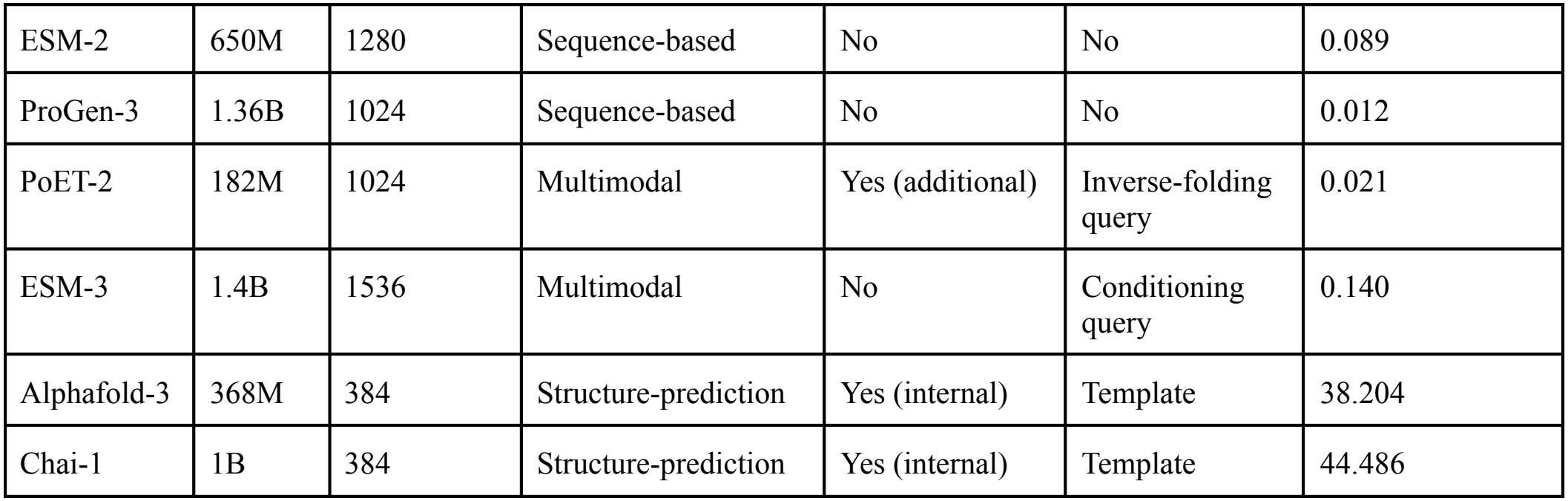
Protein Foundation Model sizes, embedding dimensions, type, accepted modalities and compute time. Timings are per-sequence costs of the production extraction pipeline on a single NVIDIA L4 GPU, for the slowest configuration of each family.

| **Model** | **Model Variant** | **Embedding dimension** | **Type** | **MSA prompt** | **Structure prompt** | **Average Compute Time per Sequence (s)** |
|---|---|---|---|---|---|---|
| One-hot | - | 20 | - | - | - | - |
| CARP | 640M | 1280 | Sequence-based | No | No | 0.039 |
| ESM-2 | 650M | 1280 | Sequence-based | No | No | 0.089 |
| ProGen-3 | 1.36B | 1024 | Sequence-based | No | No | 0.012 |
| PoET-2 | 182M | 1024 | Multimodal | Yes (additional) | Inverse-folding query | 0.021 |
| ESM-3 | 1.4B | 1536 | Multimodal | No | Conditioning query | 0.140 |
| Alphafold-3 | 368M | 384 | Structure-prediction | Yes (internal) | Template | 38.204 |
| Chai-1 | 1B | 384 | Structure-prediction | Yes (internal) | Template | 44.486 |

#### Novel Region Splits

**Figure S4:**
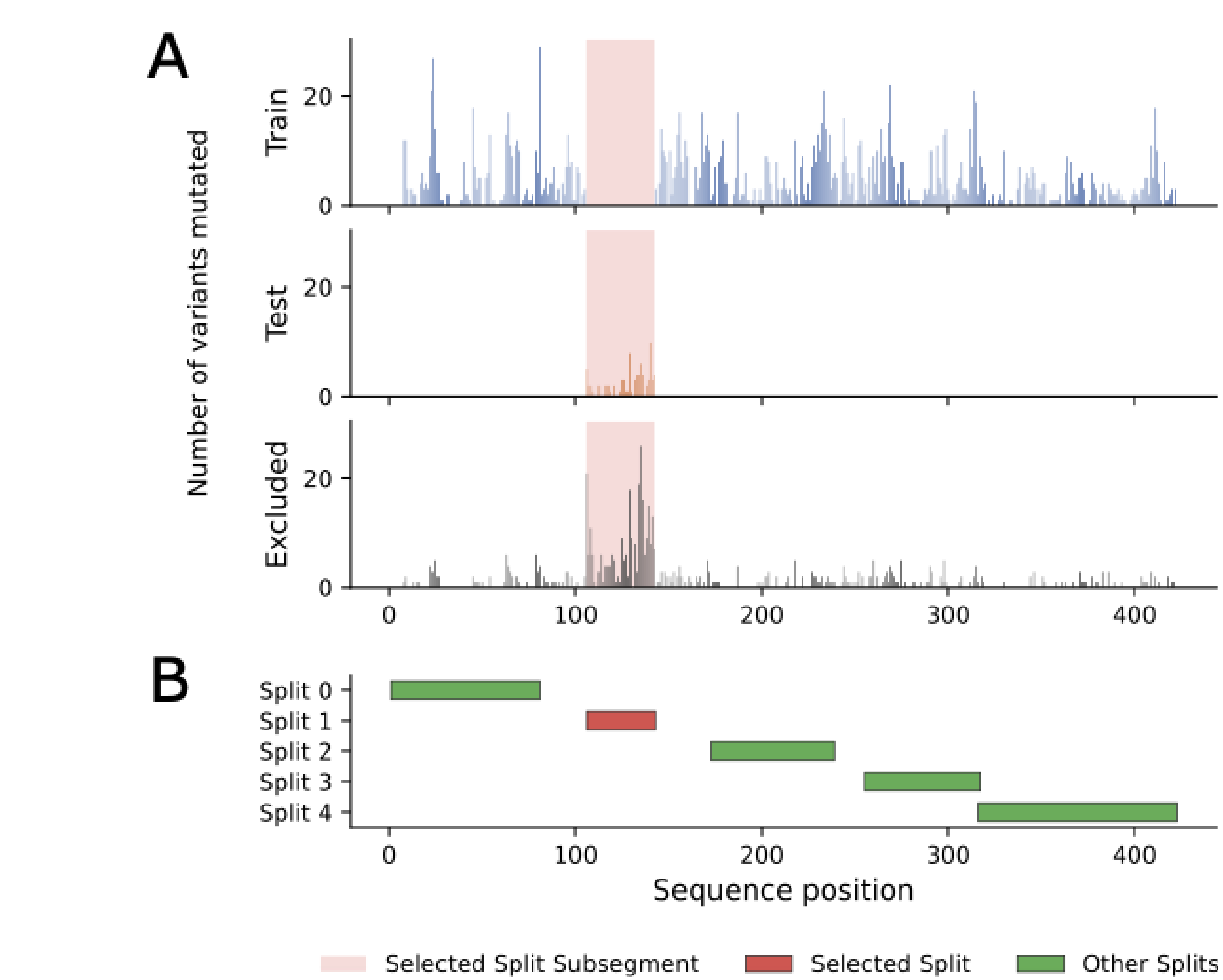
**(A)** Number of variants mutated at each position in the train, test, and excluded sets of a representative novel-region split. The shaded region represents the novel subsegment for the particular split. There are no mutations in the train set within the selected subsegment, and the test set variants contain mutations only within this region. The variants with mutations both inside and outside the subsegment are excluded from both train and test sets. **(B)** Subsegments for novel region splits across the sequence. The split for the selected subsegment visualized in (A) is highlighted in red.

##### Model Prediction Performance

**Figure S5:**
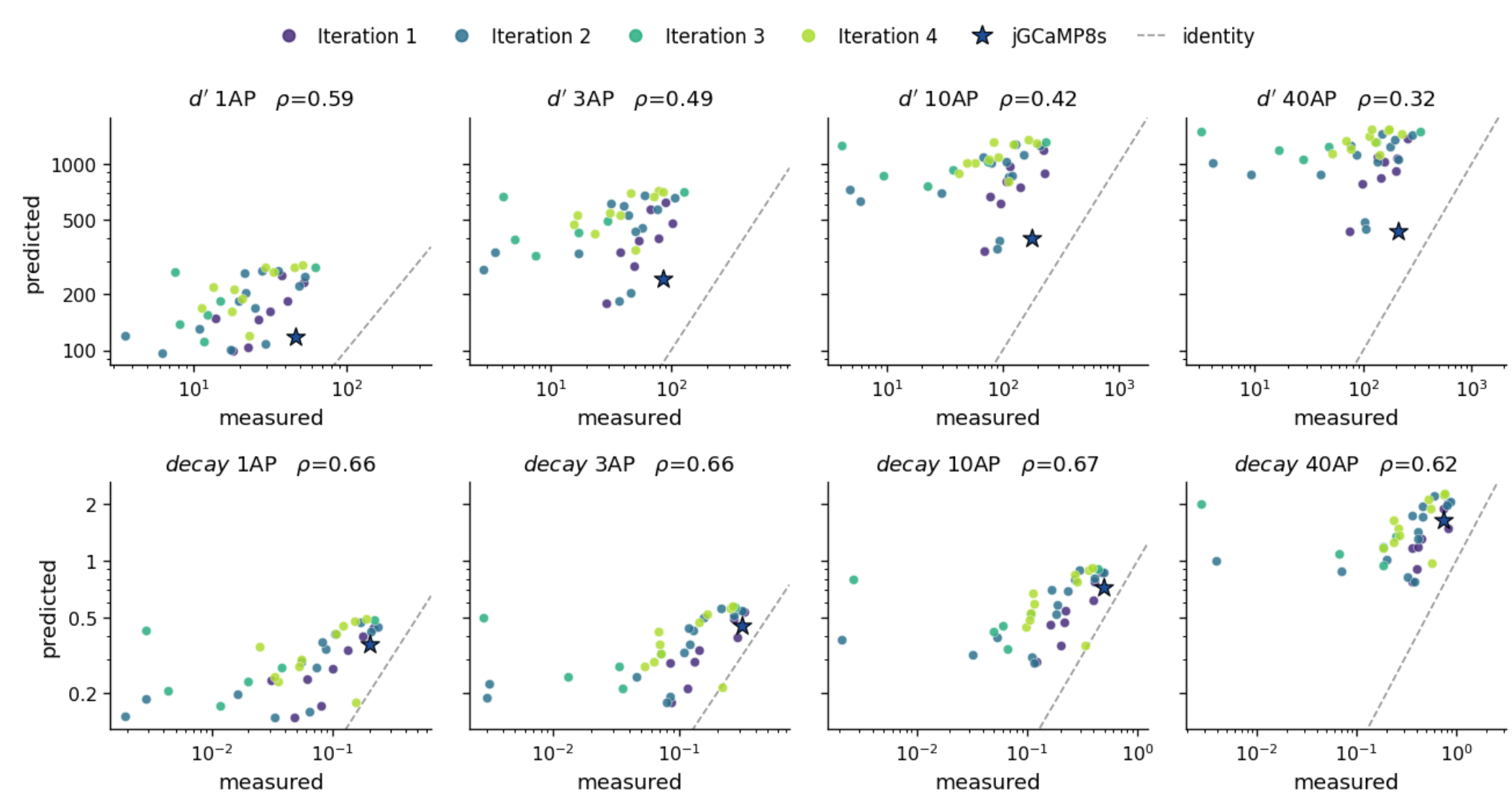
Scatter plot of model predictions plotted against measured ground truth values for the 37 designed variants.

##### Designed Variants Measured Metrics

**Table S4:** Measured median metrics for all designed variants. A variant is considered to be functional if its *d*′_10*AP*_ ≥ 10. Note that the values shown here are medians over all wells of a sequence pooled across sessions, while the ratios quoted in the text are computed per plate against same-plate jGCaMP8s

| **Variant ID** | **Mutations** | **Functional** | **d′ 1 AP** | **d′ 3 AP** | **d′ 10 AP** | **d′ 40 AP** | **Decay 1 AP** | **Decay 3 AP** | **Decay 10 AP** | **Decay 40 AP** |
|---|---|---|---|---|---|---|---|---|---|---|
| jGCaMP8s (500.688) | none (reference) | ✓ | 46.9 | 84.87 | 178.6 | 212.0 | 0.204 | 0.3115 | 0.4877 | 0.7419 |
| jGCaMP8m (500.686) | A25G M26R H315Q | ✓ | 32.58 | 60.19 | 133.9 | 170.7 | 0.08119 | 0.1146 | 0.1877 | 0.414 |
| jGCaMP8f (500.456) | M26R Y286F H315L | ✓ | 16.1 | 26.4 | 73.42 | 108.2 | 0.03165 | 0.06522 | 0.1153 | 0.2654 |
| 238.229 | T8N T114E F228S | ✓ | 31.91 | 77.83 | 142 | 197.4 | 0.09915 | 0.1419 | 0.2205 | 0.4461 |
| 238.230 | T8N V130S F228S | ✓ | 37.96 | 67.31 | 116.3 | 135.8 | 0.218 | 0.3301 | 0.4678 | 0.8172 |
| 238.231 | F228N D258G D296S | ✓ | 14 | 37.96 | 76.93 | 98.54 | 0.03119 | 0.08412 | 0.1622 | 0.356 |
| 238.232 | T114E F228N D258G | ✓ | 26.62 | 53.64 | 106.3 | 157.3 | 0.06132 | 0.1325 | 0.2186 | 0.4066 |
| 238.233 | S312G T420C | ✓ | 41.31 | 103.2 | 226.9 | 204.2 | 0.1336 | 0.2897 | 0.3937 | 0.8252 |
| 238.234 | D296S S312G | ✓ | 18.02 | 28.94 | 69.37 | 74.27 | 0.04838 | 0.08697 | 0.1205 | 0.3584 |
| Design-B (238.235) | F228N S312G | ✓ | 52.92 | 88.8 | 222.1 | 253.3 | 0.1755 | 0.2709 | 0.4103 | 0.7404 |
| 238.236 | T114E S312G | ✓ | 22.98 | 49.8 | 94.88 | 145.1 | 0.08007 | 0.1149 | 0.2016 | 0.4045 |
| 238.237 | T114E L136W S291W D338I | ✗ | 3.582 | 3.488 | 4.829 | 4.115 | 0.00285 | 0.003092 | 0.00211 | 0.003886 |
| 238.238 | T8N N96L V130S F228S | ✓ | 27.88 | 40.65 | 78.62 | 86.1 | 0.2363 | 0.312 | 0.4935 | 0.8602 |
| 238.239 | T8N T114E V130S F228S | ✓ | 19.92 | 57.68 | 111.4 | 134.8 | 0.05522 | 0.1197 | 0.1872 | 0.4088 |
| 238.240 | T8N V130S F228S D338V | ✓ | 21.69 | 31.75 | 67.93 | 76.26 | 0.1041 | 0.1572 | 0.27 | 0.4621 |
| 238.241 | T114E F228N D258G H315G | ✗ | 6.237 | 2.805 | 5.871 | 9.246 | 0.001911 | 0.002977 | 0.03199 | 0.07033 |
| 238.242 | T114E F228N D258G G364M | ✓ | 25.14 | 50.16 | 119.3 | 210.9 | 0.07366 | 0.108 | 0.1812 | 0.4111 |
| 238.243 | T114E F228N D258G D296S | ✓ | 10.87 | 16.96 | 29.51 | 39.85 | 0.01624 | 0.04587 | 0.0539 | 0.202 |
| 238.244 | V130S F228N S312G | ✓ | 35.69 | 59.84 | 128.6 | 148.5 | 0.1686 | 0.2124 | 0.2986 | 0.5924 |
| 238.245 | F228N S312G T420C | ✓ | 53.58 | 106.5 | 207.1 | 284.1 | 0.2054 | 0.2677 | 0.4016 | 0.8033 |
| 238.246 | F228N S291W S312G | ✓ | 21.84 | 44.04 | 107.9 | 175.6 | 0.08697 | 0.1278 | 0.2314 | 0.4536 |
| 238.247 | E88V T114E L136W S291W D338V | ✗ | 8.173 | 5.115 | 9.376 | 16.63 | 0.004357 | 0.01299 | 0.04927 | 0.06615 |
| 238.248 | — | — | — | — | — | — | — | — | — | — |
| 238.249 | T114E V130S F228N D258G D338V | ✓ | 14.99 | 29.83 | 73.56 | 131.5 | 0.0373 | 0.07101 | 0.1072 | 0.2456 |
| 238.250 | T114E F228N D258G H315G D338V | ✓ | 11.72 | 7.62 | 22.16 | 28 | 0.01176 | 0.0353 | 0.06592 | 0.1824 |
| 238.251 | T114E F228N D258G S291W D338V | ✓ | 12.47 | 16.97 | 37.33 | 47.64 | 0.01979 | 0.03359 | 0.06064 | 0.1859 |
| 238.252 | D296S S312G T420C | ✓ | 29.69 | 46.35 | 93.49 | 102.4 | 0.06399 | 0.0848 | 0.1097 | 0.3221 |
| 238.253 | K132R D296S S312G | ✓ | 17.54 | 36.82 | 89.61 | 104.4 | 0.0328 | 0.07904 | 0.1155 | 0.3777 |
| Design-A (238.254) | V130S F228N S312G T420C | ✓ | 62.23 | 127.4 | 237.2 | 332.3 | 0.2201 | 0.2749 | 0.4384 | 0.7707 |
| 238.255 | V130S F228N S312G D338V | ✗ | 7.632 | 4.033 | 4.118 | 3.152 | 0.002842 | 0.002815 | 0.002676 | 0.002724 |
| Design-C (238.256) | F228N S312G D338V | ✓ | 49.43 | 77.13 | 151.1 | 197.0 | 0.08171 | 0.1174 | 0.1678 | 0.3621 |
| 238.257 | T8N Y64H T114E V130S F228S D338V | ✓ | 13.58 | 16.53 | 57.0 | 76.28 | 0.02496 | 0.06887 | 0.1119 | 0.2369 |
| 238.258 | T8N T114E V130S F228S K295R D338V | ✓ | 18.62 | 30.88 | 75.41 | 128.1 | 0.05457 | 0.07042 | 0.1156 | 0.2584 |
| 238.259 | T114E V130S F228N D258G D296S D338V | ✓ | 17.79 | 23.0 | 41.5 | 51.25 | 0.03512 | 0.05355 | 0.09648 | 0.184 |
| 238.260 | T114E V130S F228N D258G K295R D338V | ✓ | 20.71 | 37.93 | 90.37 | 112.7 | 0.05256 | 0.0709 | 0.1063 | 0.2653 |
| 238.261 | T114E V130S F228N D258G S291W D338V | ✓ | 11.28 | 15.71 | 48.61 | 68.74 | 0.03279 | 0.06258 | 0.106 | 0.2342 |
| 238.262 | T114E D148E F228N D258G H315G D338V | ✓ | 23.38 | 50.34 | 112.8 | 140.2 | 0.1566 | 0.218 | 0.3361 | 0.5747 |
| 238.263 | V130S L144M F228N S312G T420C | ✓ | 45.54 | 78.08 | 166.5 | 166.9 | 0.153 | 0.253 | 0.3565 | 0.7366 |
| 238.264 | N96L V130S F228N S312G T420C | ✓ | 51.33 | 85.77 | 197.2 | 226.6 | 0.1905 | 0.2659 | 0.3823 | 0.7573 |
| 238.265 | V130S F228N D338V | ✓ | 29.58 | 46.02 | 83.48 | 117.9 | 0.1225 | 0.1663 | 0.2715 | 0.5241 |
| 238.266 | V130S F228N K295R S312G D338V | ✓ | 33.35 | 71.03 | 123.4 | 173.3 | 0.1053 | 0.1432 | 0.2798 | 0.5508 |

